# Enhanced RA signaling promotes macrocephaly in *kmt2e* zebrafish mutants

**DOI:** 10.64898/2026.12.10.772939

**Authors:** Brandon L. Bastien, Verdion Martina, Summer B. Thyme

**Affiliations:** Department of Biochemistry and Molecular Biotechnology, UMass Chan Medical School, Worcester, MA, USA; Department of Neurobiology, The University of Alabama at Birmingham Heersink School of Medicine, Birmingham, AL, USA

## Abstract

Hundreds of genes are linked to autism; however, mechanisms through which individual genes contribute to autism remain poorly understood. Rare neurodevelopmental conditions caused by disruption of single genes that are also linked to autism provide a framework to investigate candidates for their contributions to neurodevelopment. This may reveal molecular pathways that could be novel pharmacological targets. In this study, we investigated the relationship between brain development and the zebrafish gene *kmt2e*. The human ortholog, *KMT2E/MLL5*, is linked to *KMT2E-*related disorder, autism, and schizophrenia. In zebrafish, loss of *kmt2e* increased brain size, reminiscent of macrocephaly seen in individuals with *KMT2E-*related disorder. Transcriptomic analysis and experimental validation revealed enhanced retinoic acid (RA) signaling, increased progenitor cells at 2 days post-fertilization (dpf), increased development of noradrenergic neurons, and upregulation of genes involved in transcription and splicing. Inhibition of RA signaling mitigated the molecular and cellular phenotypes in *kmt2e* mutants. Together, these results support a model in which enhanced RA signaling promotes excess neural proliferation, increasing the pool of cells for neuronal differentiation, thus contributing to the increases in brain size observed in *kmt2e* mutants.

**Author Summary:** *KMT2E* is a gene with high clinical relevance due to its association with autism, schizophrenia, and a rare neurodevelopmental disorder. Loss of function of *KMT2E* can cause macrocephaly in humans; however, the structural changes and upstream mechanisms that cause this are unclear. Here, we investigated the relationship between brain development and the conserved zebrafish gene *kmt2e*. Loss of *kmt2e* caused increases in brain size. Transcriptomic analysis with experimental validation revealed elevated retinoic acid signaling, increased proliferating cells, and more differentiated noradrenergic neurons in the brainstem in *kmt2e* mutants. Inhibiting retinoic acid signaling in these mutants mitigated the increase in the number of differentiated noradrenergic neurons and ameliorated the increase in brain size, positioning enhanced retinoic acid signaling as an upstream mechanism of the macrocephaly.

## Introduction

Neurodevelopmental conditions like autism are heterogeneous conditions that can have profound effects on everyday life. autism is characterized by several behavioral symptoms, including sensory sensitivity, repetitive behaviors, social communication deficits, and, in a subset of individuals, intellectual disability [1–3]. Autism has been linked to hundreds of genes [4], and mutations in these genes can act alone with large effects on behavior, act in combination with other genes, and/or be influenced by the environment [5]. This makes developing genetic models of autism in animal and *in vitro* systems difficult, as investigation into individual genes must be prioritized unless dozens are studied in parallel. A subset of autism genes are also causal for rare neurodevelopmental conditions, typically based on the nature of the mutations. Prioritizing these genes, which, when mutated, can have large effects on the brain, can help elucidate more direct relationships among genes, molecular pathways, and phenotypes relevant to autism and other neurodevelopmental conditions.

One such gene causative of a specific neurodevelopmental condition is *KMT2E* (also called *MLL5*)*. KMT2E* is linked to *KMT2E*-related neurodevelopmental disorder (*KMT2E*-NDD), also called O’Donnell-Luria–Rodan syndrome [6,7]. This condition can present with similar features to autism, including epilepsy and mild to moderate developmental delay and intellectual disability [6,7]. An additional characteristic associated with *KMT2E* mutations is macrocephaly, or an enlarged brain, although the nature of the *KMT2E* mutation can also cause microcephaly [6–8]. Other reported brain structure changes include ventricular enlargement (ventriculomegaly) and incomplete inversion of the hippocampus [9]. Physical features that can present in *KMT2E-*related neurodevelopmental disorders can include frontal bossing or bulging of the forehead, deep-set eyes, and cupped ears [9]. Mutations in *KMT2E* linked to *KMT2E-*NDD often affect the gene’s coding region, including frameshift, nonsense, or missense mutations, or protein-truncating mutations, thereby affecting protein function [6,8,9].

*KMT2E* encodes the protein lysine N-methyltransferase 2E. This protein is unique compared to other members of the *KMT2* family because, even though it has a SET domain like other methyltransferases, this domain lacks catalytic activity [10]. Instead, its plant homeodomain (PHD) zinc finger binds to H3K4 modifications and likely recruits partner proteins to these sites [11]. Thus, *KMT2E* acts as an epigenetic regulator that reads histone accessibility and facilitates changes in gene expression through recruitment and/or scaffolding [9,12]. Mechanistically, *KMT2E* has well-established roles in proliferation, including regulating cell cycle progression [13]. Overexpression of *KMT2E* also increases the sensitivity of APL leukemic cells to RA-induced granulocytic differentiation [14]. Because much of what is known about how *KMT2E* regulates the cell cycle has been in the context of cancer, roles for regulation of neurogenesis in the brain are undefined.

Although the clinical relevance between *KMT2E* and neurodevelopmental disorders is clear, relatively little is known about how *KMT2E* mechanistically affects the brain to perturb behavior. One study in mice found that *Kmt2e^+/-^* haploinsufficiency caused social deficits, anxiety-like behaviors, brain structure changes, and an increase in the number and size of amygdala neurons [15]. Another study in mice showed that microglial activation was reduced in *Kmt2e^+/-^* mice, which they linked to reduced synapse elimination [16]. A screen in zebrafish also identified macrocephaly and behavioral changes in larval zebrafish [17]. Thus, *KMT2E* appears to have conserved roles in modulating brain size; however, this process is poorly understood. Studies of *KMT2E* in other contexts may hint at potential mechanisms, as *KMT2E* influences sensitivity to RA signaling in acute promyelocytic leukemia (APL) cells [14], and RA signaling does have known roles in neurodevelopment [18], including neurogenesis and proliferation of neurons in various regions of the brain [19–21] and differentiation of neurons, like noradrenergic neurons [22]. In zebrafish, pharmacological inhibition of RA signaling causes reduced head size [23] and loss of *Rdh10,* a RA synthesis gene in mice, caused microcephaly in early development [21]. Still, the only link between RA signaling and *KMT2E* was observed in cell lines that do not model the nervous system, so it remains unclear whether RA signaling or other molecular pathways are perturbed in *KMT2E* mutants to cause brain structural phenotypes.

In addition to identifying the causes of macrocephaly by *KMT2E*, understanding the underlying brain structure changes is also critical. Macrocephaly can result from perturbations to several molecular pathways, including reduced apoptosis, impaired synaptic pruning, increased cell proliferation, or excessive axonal and/or dendritic growth [24,25]. Previous studies in mice showed that mutating *Kmt2e* causes an increase in the number and size of neurons in the amygdala [8], but other characterizations of *KMT2E-*induced macrocephaly phenotypes in model organisms are limited. Defining how macrocephaly manifests in *KMT2E* mutations and identifying the molecular pathways *KMT2E* influences could guide treatment strategies.

In this study, we aimed to understand the mechanisms that lead to macrocephaly in *kmt2e* zebrafish mutants to better understand how *KMT2E* contributes to brain development. Through transcriptomic experiments validated by immunohistochemistry and RT-qPCR, we defined roles of *kmt2e* in neuron development, RA signaling, and splicing. Follow-up pharmacological experiments further investigated the interplay of RA signaling and neuron development.

## Results

### Novel *kmt2e* promoter-targeting mutation leads to macrocephaly and gene expression changes

Our previous screen in zebrafish showed that mutating the coding region of the *kmt2e* gene caused macrocephaly/increases in brain structure (tERK) and altered brain activity (phosphorylated pERK/total ERK) [17] (Figure 1A). To minimize genetic compensation [26,27], common in zebrafish mutants, we generated a new promoter-targeting mutation (*kmt2e^uab455^*). This promoter-targeting strategy successfully reduced the RNA level of homozygous mutants beyond that of our protein-targeting allele for both *kmt2e* (Figure S1). We confirmed the promoter-targeting strategy’s effectiveness by generating a new allele of an unrelated mutant, *sbno1*, and again reducing the RNA level of homozygous mutants compared with the protein-targeting allele, which also has published neural phenotypes [17] (Figure S1). The brain activity and structural maps of the new *kmt2e* homozygous mutant at 6 dpf (Figure 1B) were similar to those of the published line. The clear reductions in mRNA levels with these types of alleles, along with the similar phenotypes, support that this new mutant is also a *kmt2e* loss-of-function without genetic compensation.

**Figure 1:**
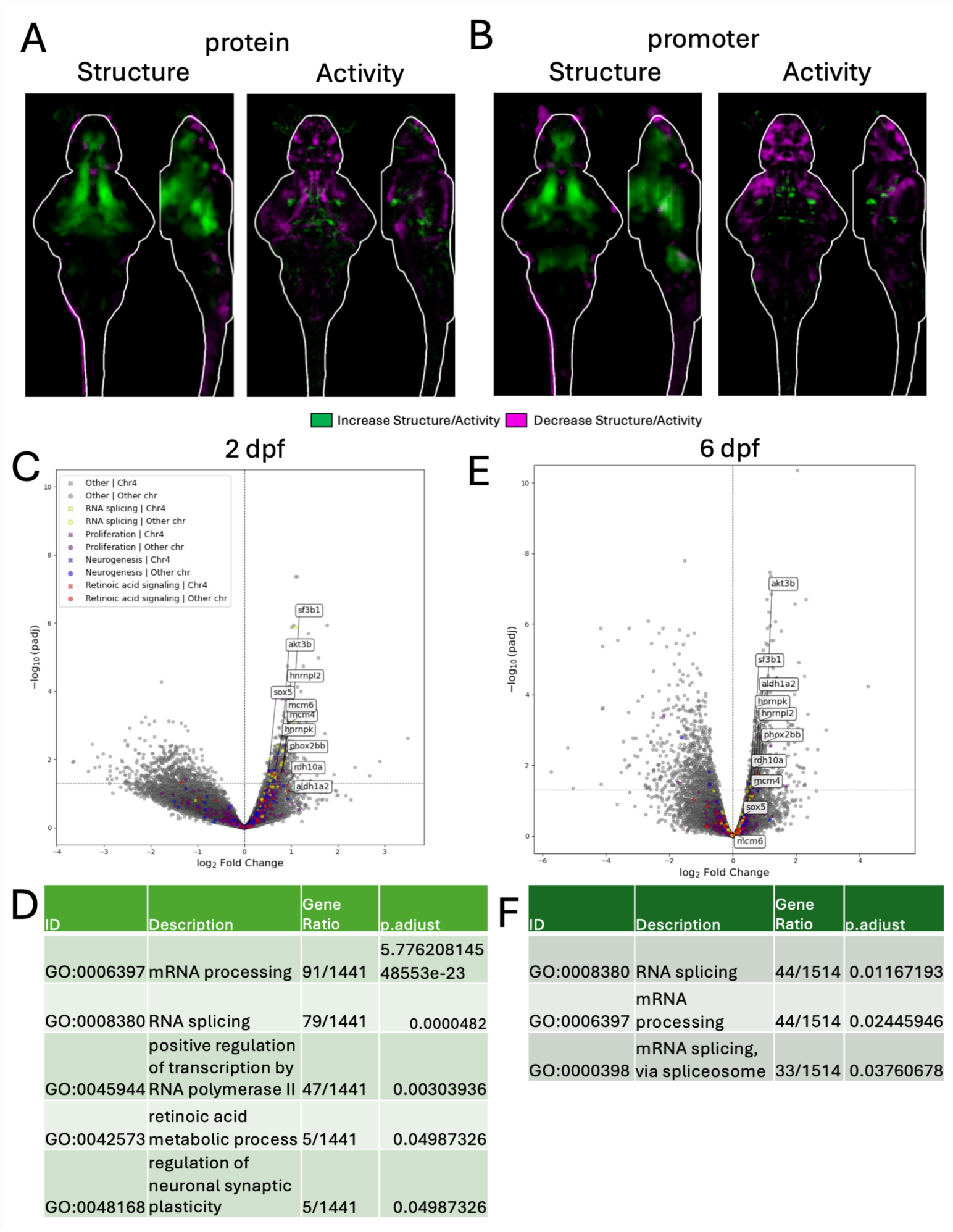
***kmt2e* loss-of-function causes increased brain structure and broad dysregulation of gene expression.** A-B) Brain structure and activity maps at 6 dpf of our A) previously published protein-targeting *kmt2e* mutants [17] and B) our new promoter-targeting mutant (mutant n=24, heterozygous + wildtype n=64). Fish are co-stained for total-Erk for structural analysis and phospho-Erk used as a proxy for brain activity when normalized to total-Erk. These maps are representations of areas with statistically significant differences in mutants compared to wildtype siblings in structure or activity, with green indicating increases in activity/structure and pink representing decreases in activity/structure. C, E) Volcano plots representing changes in gene expression in *kmt2e* promoter mutants compared to wildtype controls at C) 2 dpf in the published protein-targeting allele and E) 6 dpf in the promoter-targeting allele. D, F) Select top terms from Gene Ontology (GO) analysis from RNA sequencing analysis for D) 2 dpf and F) 6 dpf. Wildtype n=4 for 2 dpf and 6 dpf experiments, and mutant n=4 for 6 dpf experiments and 5 for 2 dpf experiments.

We were next interested in what molecular processes might be disrupted in this mutant. We performed bulk RNA-sequencing on larval heads of wildtype and homozygous mutant at 6 dpf and 2 dpf, an earlier time point without substantially increased brain size (Figure S2A), preceding the 6 dpf phenotype. At 2 dpf, we found dysregulation of more than 1200 genes using an adjusted p-value threshold of 0.05 (Figure 1C, Tables S1-2). Gene ontology (GO) analysis revealed terms related to RNA splicing, chromatin remodeling, neurodevelopment, and retinoic acid (RA) signaling (Figure 1D, Table S3). At 6 dpf, we found dysregulation of more than 1600 genes using an adjusted p-value threshold of 0.05 (Figure 1E, Tables S4-5). Most GO terms identified at 6 dpf were related to mRNA splicing (Figure 1F, Table S6). We also generated RNA sequencing data at an intermediate timepoint of 3 dpf, and differences in RNA splicing genes were still detected (Figure S2B-D, Table S7-9). From these sequencing results, the most intriguing dysregulated processes included neurodevelopment/neural proliferation, RA signaling, and RNA splicing

### *kmt2e* causes an increase in the number of noradrenergic and proliferating neural cells

The RNA sequencing suggested noradrenergic neurons were affected by *kmt2e* mutations. In particular, *phox2bb,* which encodes a key gene involved in noradrenergic neuron development [22], was upregulated in the *kmt2e* mutants at 2 and 6 dpf (Figure 2A). Immunohistochemical staining for tyrosine hydroxylase (TH), an important enzyme in catecholamine production, and total-Erk, for brain structural information, revealed substantially more signal in the mutant hindbrain (Figure 2B). Noradrenergic neuron cell bodies are spatially restricted in the zebrafish, mostly constrained to the AP/area postrema, the bilateral MO/medulla, and the bilateral locus coeruleus. To quantify this result, we counted the number of TH+ neurons in two of the noradrenergic centers of the zebrafish brain, the AP and bilateral MO regions. We found that *kmt2e* homozygous mutants had a significant increase in the number of TH+ cells in the AP and MO (Figure 2C). Our automated brain mapping pipeline used for pErk analysis [17,28] also indicated increased TH staining in the brainstem region of registered images (Figure 2D). At 2 dpf, we found similar significant differences in cell count in hindbrain/brain stem (Figure S3). These results show that noradrenergic neurons are increased in *kmt2e* mutants, complementing the transcriptomics.

**Figure 2.**
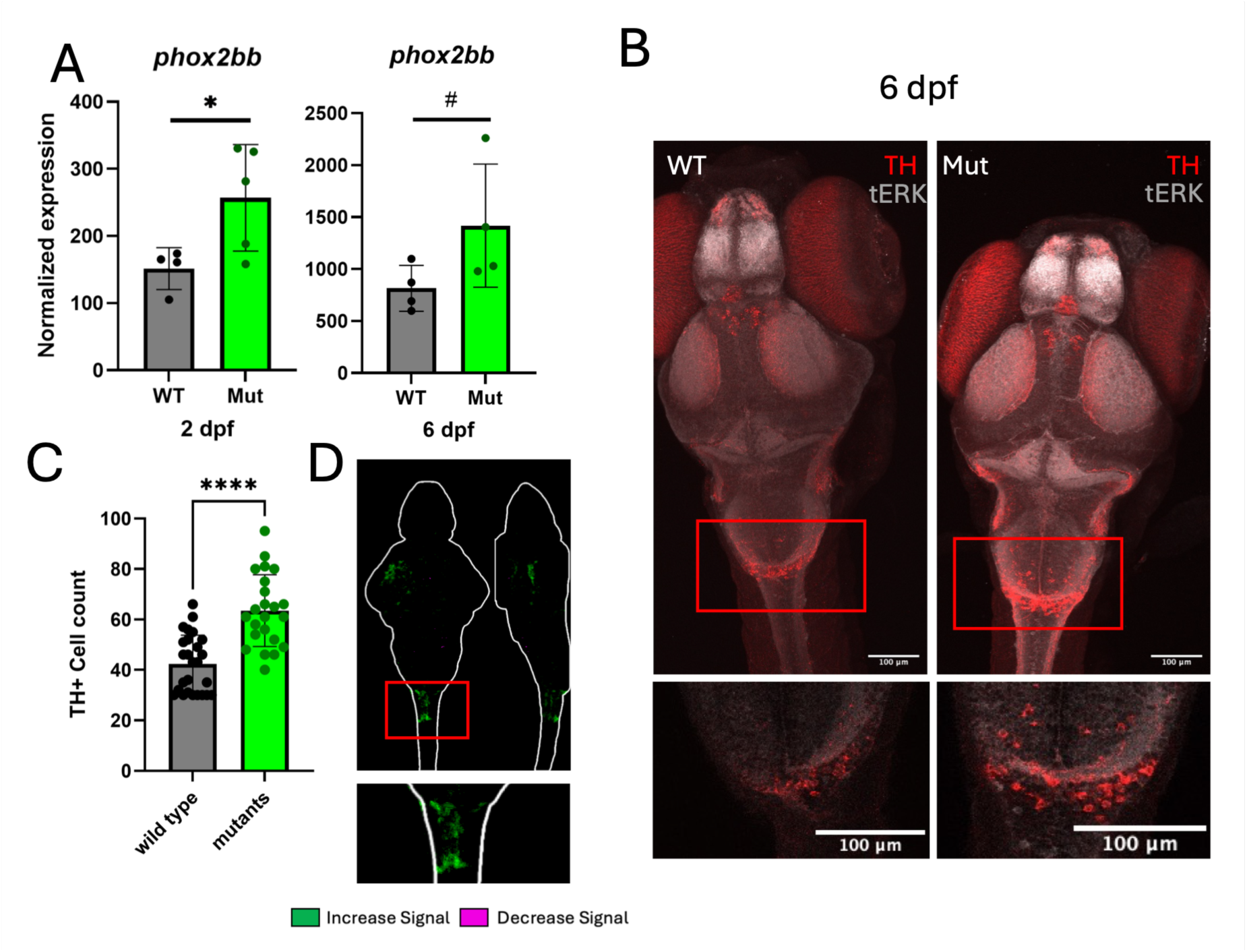
Increases in noradrenergic neurons in the brainstem region in *kmt2e* mutants. A) Bar plot representing normalized expression of the noradrenergic neuron development gene *phox2bb* in 2 dpf and 6 dpf *kmt2e* mutant and sibling wildtype control samples derived from RNA sequencing data. Wildtype n=4 for 2 dpf and 6 dpf experiments, and mutant n=4 for 6 dpf experiments and 5 for 2 dpf experiments. B) Representative images of tyrosine hydroxylase (TH, red) and total-Erk (tErk, gray) in *kmt2e* mutant and sibling wildtype control 6 dpf fish. C) Quantification of TH+ cell count in mutant and wildtype siblings (Wildtype n=26, Mutant n=23). D) Map representing differences in TH signal in mutants compared to wildtype siblings in images registered to a reference image. These are representations of areas showing statistically significant differences in structure or activity, with green indicating increases and pink decreases. Wildtype n=34 and mutant n=27. Ns=not significant; Welch’s t-test: * p<0.05; ** p<0.01; *** p<0.001, **** p<0.0001, # p<0.1, ## p<0.15. RNA-seq-derived plots denote adjusted p-values.

We next wanted to investigate if increased proliferation helped explain this increase in noradrenergic neuron number. Our 2 dpf sequencing results hinted at enhanced neural proliferation and differentiation. Expression of genes related to neural proliferation (Figure 3A-C, Supplemental Figure 4), including *mcm4*, *mcm6*, and *mki67*, was significantly elevated or was trending upward. *sox3,* a gene related to neural progenitors, also trended upward. Furthermore, expression of *neurod1* and *sox5*, genes expressed when a neuron has exited the cell cycle and committed to become a neural precursor, was also elevated. Notably, *MCM4, MCM6,* and *SOX5* are associated with autism, with scores of 2 or higher in the SFARI’s gene scoring database [4], and mutations in *SOX5* cause a rare neurodevelopmental condition called Lamb-Shaffer syndrome [29]. At 6 dpf, the expression of these genes in the mutants was similar to wildtype siblings (Figure 3A-C, Figure S4), suggesting the extended proliferation window could be transient.

**Figure 3.**
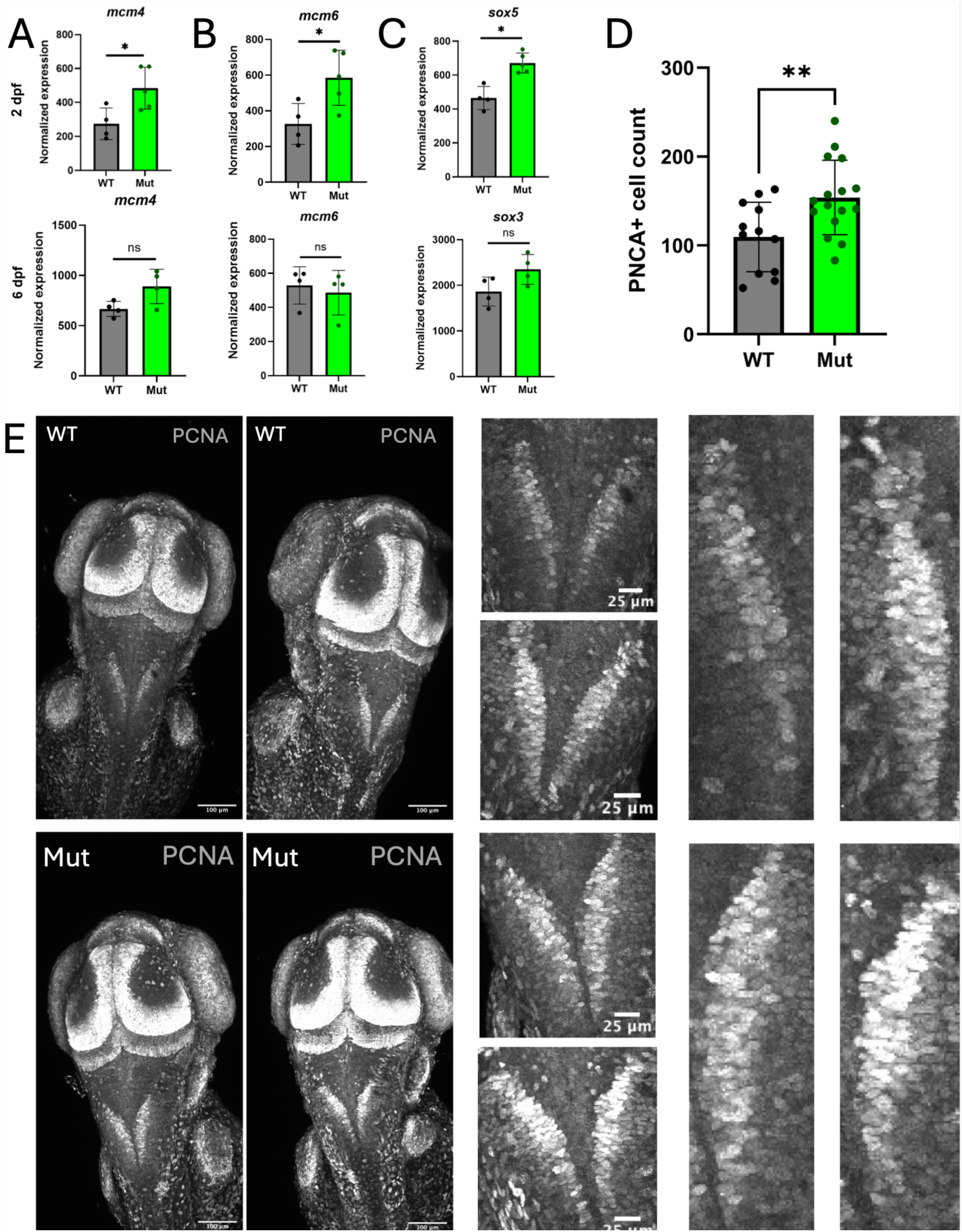
Increases in proliferation and neurogenesis in *kmt2e* mutants. A-C) Bar plot representing normalized expression of several autism-related proliferation (*mcm4, mcm6)* and neurogenesis (*sox5*) genes in 2 dpf and 6 dpf *kmt2e* mutant and sibling wildtype control samples. derived from RNA sequencing data. Wildtype n=4 for 2 dpf and 6 dpf experiments and mutant n=4 for 6 dpf experiments and 5 for 2 dpf experiments. D) Quantification of PCNA+ cell count in mutant and wildtype sibling 2 dpf fish (Wildtype n=12, Mutant n=16). E) Representative images of PCNA in *kmt2e* mutant and sibling wildtype control fish. Welch’s t-test: Ns=not significant; * p<0.05; ** p<0.01; *** p<0.001, **** p<0.0001, # p<0.1, ## p<0.15. RNA-seq-derived plots denote adjusted p-values.

To validate RNA sequencing, we performed IHC on 2 dpf fish, staining for PCNA, a marker of proliferating cells. We quantified the total number of PCNA+ cells in the bilateral clusters of proliferating cells in the hindbrain (Figure 3D-E). Aligning with the RNA sequencing results, we found a significant increase in the number of PCNA+ cells in homozygous mutants (Figure 3D-E). These results suggest that loss of *kmt2e* is enhancing the number of proliferating cells, which in turn impacts the number of cells that go on to differentiate into neurons, such as the noradrenergic neurons in the AP and MO. This also suggests that the increased brain structure induced by *kmt2e* loss is at least in part due to increased cell counts and not exclusively changes in projections or synapses.

### *kmt2e* enhances RA signaling

We next wanted to understand how mutations in *kmt2e* led to this increased proliferation. Our sequencing data showed that RA signaling was disrupted in *kmt2e* homozygous mutants (Figure 4A), and retinoic acid signaling affects the development of noradrenergic neurons in the zebrafish hindbrain [30]. This was particularly compelling because prior research showed that *kmt2e*-mediated epigenetic reprogramming in response to RA signaling occurs in leukemic cell lines [14], and inhibition of RA signaling is known to reduce zebrafish head size [23]. Additionally, RA signaling affects differentiation of noradrenergic neurons, acting downstream of programming by *phox2b* [22], suggesting a relationship with our findings in noradrenergic neurons (Figure 2). Using an established RA sensor [31], we compared RA signaling between *kmt2e* homozygous mutants and sibling wildtypes at 6 dpf. We found that *kmt2e* mutants had an expansion of RA-induced GFP signal that extended farther into the hindbrain compared to controls (Figure 4B). Quantification of volume, mean intensity, and integrated density (volume x mean) confirmed this expansion, as all three metrics were greater in the mutants than wildtype siblings. Together with the sequencing data and GO analysis (Figure 1C), these results point to enhanced RA signaling in *kmt2e* mutants.

**Figure 4:**
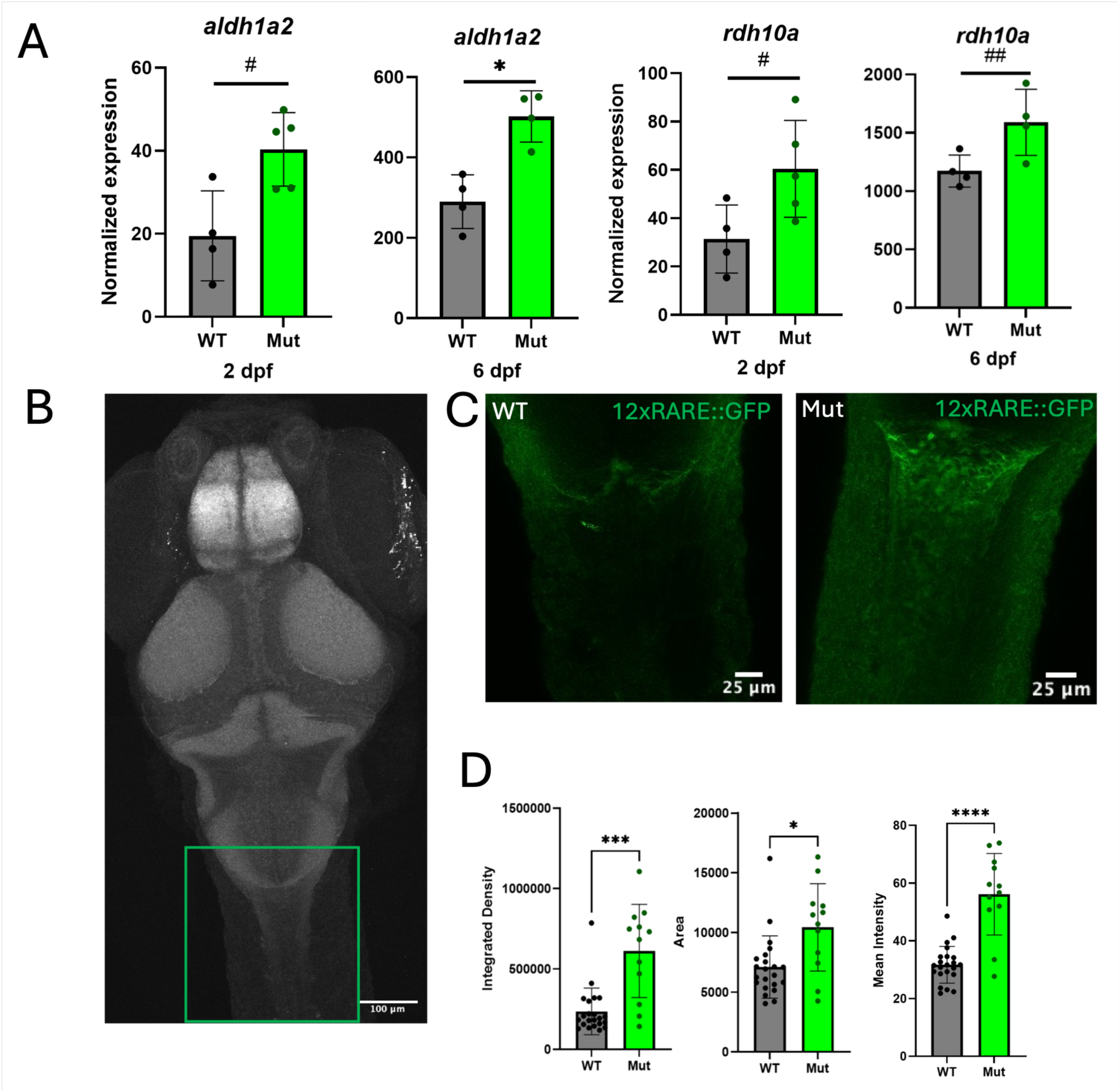
Increases in RA signaling in *kmt2e* mutants. A) Bar plots representing normalized expression of RA production enzymes (*aldh1a2* and *rdh10a*) in 2 dpf and 6 dpf *kmt2e* mutant and sibling wildtype samples derived from RNA sequencing data. Wildtype n=4 for 2 dpf and 6 dpf experiments, and mutant n=4 for 6 dpf experiments and 5 for 2 dpf experiments. B) Image of total-Erk in the 6 dpf larval brain with an outline of the brainstem region where there is concentrated RA signaling. C) Representative images of GFP in *kmt2e* mutants and wildtype siblings with the *12xRARE:EGFP* (green) construct at 6 dpf. D) Quantification of integrated density, area, and mean intensity of the GFP signal in mutants and wildtypes (Wildtype n=22, Mutant n=12). Welch’s t-test: Ns=not significant; * p<0.05; ** p<0.01; *** p<0.001, **** p<0.0001, # p<0.1, ## p<0.15. RNA-seq-derived plots represent adjusted p-values, though unadjusted p-values were significant (p<0.05).

### Inhibition of RA signaling reduces macrocephaly in *kmt2e* mutants

Because of the increased RA signaling and RA’s role in neurodevelopment, we next wanted to determine if pharmacological inhibition would ameliorate the mutant neural phenotypes. We raised 2 dpf fish in 20 ug/L and 40 ug/L of the RA signaling inhibitor BMS493 [32] until 6 dpf and repeated the brain activity and structure mapping. Homozygous mutants treated with the drug exhibited weaker increases in brain structure (tErk), normalized to the drug-treated wildtypes, compared to the mutants treated with DMSO, normalized to DMSO-treated wildtypes, and this reduction was stronger at the higher dose (Figure 5A, Figure S5). Notably, while the larger dose eliminated most of the statistical differences in brain structure between siblings and homozygous mutants, the larger dose also enhanced brain activity differences, while the smaller dose greatly reduced differences in brain activity. To complement the structural mapping, we performed immunostaining of TH also with pharmacological inhibition. Homozygous mutants treated with the RA signaling inhibitor had significantly fewer TH+ cells than mutants treated with DMSO; however, they still had more TH+ cells than wildtype fish. Treatment with the RA signaling inhibitor did not affect the number of TH+ cells in wildtype fish (Figure 5B-D). Collectively, the brain activity and TH staining experiments indicate that inhibiting RA signaling in *kmt2e* mutants partially ameliorates their neural phenotypes.

**Figure 5:**
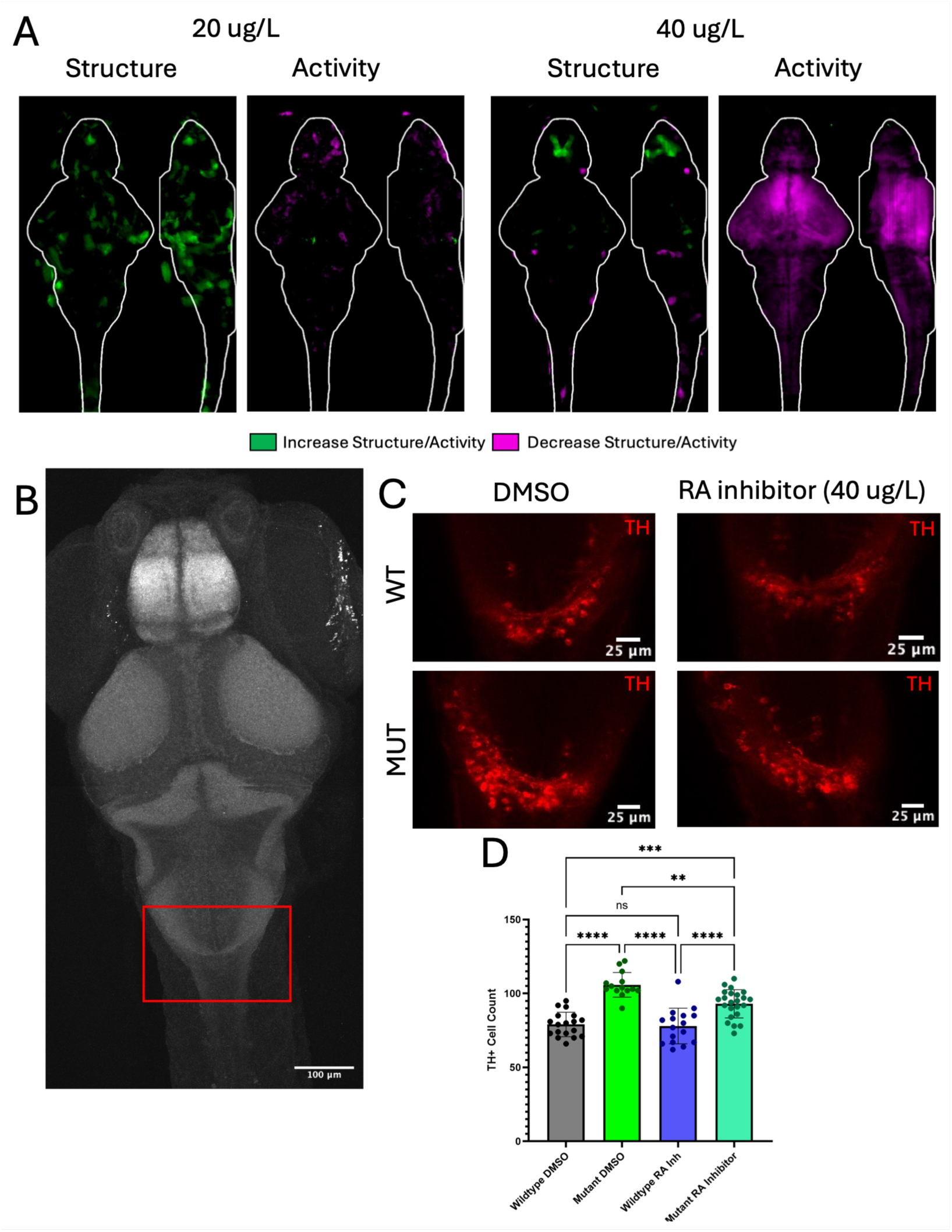
RA signaling inhibition ameliorates brain structural phenotypes. A) Brain structure and activity maps of *kmt2e* mutants treated with the RA inhibitor BMS493 compared to wildtype siblings treated with BMS493 at 6 dpf. These are representations of areas with statistically significant differences in mutants compared to wildtype siblings in structure or activity, with green indicating increases in activity/structure and pink representing decreases in activity/structure. Mutant n=8 for the 20 ug/L experiment and n=29 for the 40 ug/L experiment, and the heterozygous + wildtype n=57 for the 20 ug/L experiment and 44 for the 40 ug/L experiment. B) Image of total-Erk in the 6 dpf larval brain with an outline of the AP and MO region where there were increases in noradrenergic neurons in *kmt2e* mutants. C) Representative images of TH IHC stain (red) of DMSO- or RA inhibitor/BMS493 treated *kmt2e* mutant and wildtype sibling controls. D) Quantification of TH+ cell counts in the four conditions (Wildtype DMSO n=18, Wildtype RA inhibitor n=16, Mutant DMSO n=14, Mutant RA inhibitor n=23). One-Way ANOVA with Tukey HSD post hoc tests: * p<0.05; ** p<0.01; *** p<0.001, **** p<0.0001

### Inhibition of RA signaling reduces splicing genes

RA signaling has established roles in regulating post-transcriptional modifications, such as mRNA processing and splicing machinery [33]. Because splicing genes were enriched in the GO analysis, we wanted to determine if RA inhibition would ameliorate the increased expression of splicing genes. Several splicing genes were upregulated in the RNA-seq dataset, including *hnrnpl2*, *hrnnpk*, *sf1* and *sf3b1* (Figure 6A-D), all of which are orthologs of autism-related genes with SFARI ranks of 1 or 2 [4]. *HNRNPK* also causes *HNRNPK*-related disorder/Au-Kline syndrome, which has developmental delay, moderate-to-severe intellectual disability, and facial features as symptoms of the syndrome [34,35]. We performed RT-qPCR on fish treated with DMSO or the inhibitor, normalizing expression to a gene predominantly expressed in photoreceptor cells, *otx5* (see Methods). We replicated the increase in *hnrnpk* and *sf3b1* expression in homozygous mutants seen in the initial RNA-seq results and saw that treatment with the inhibitor significantly reduced *hnrnpk* and *sf3b1* expression, with more variable effects on the wildtype (Figure 6E). Collectively, these results suggest inhibition of RA has genotype-specific effects on brain structure, noradrenergic neuron development, and splicing machinery expression.

**Figure 6:**
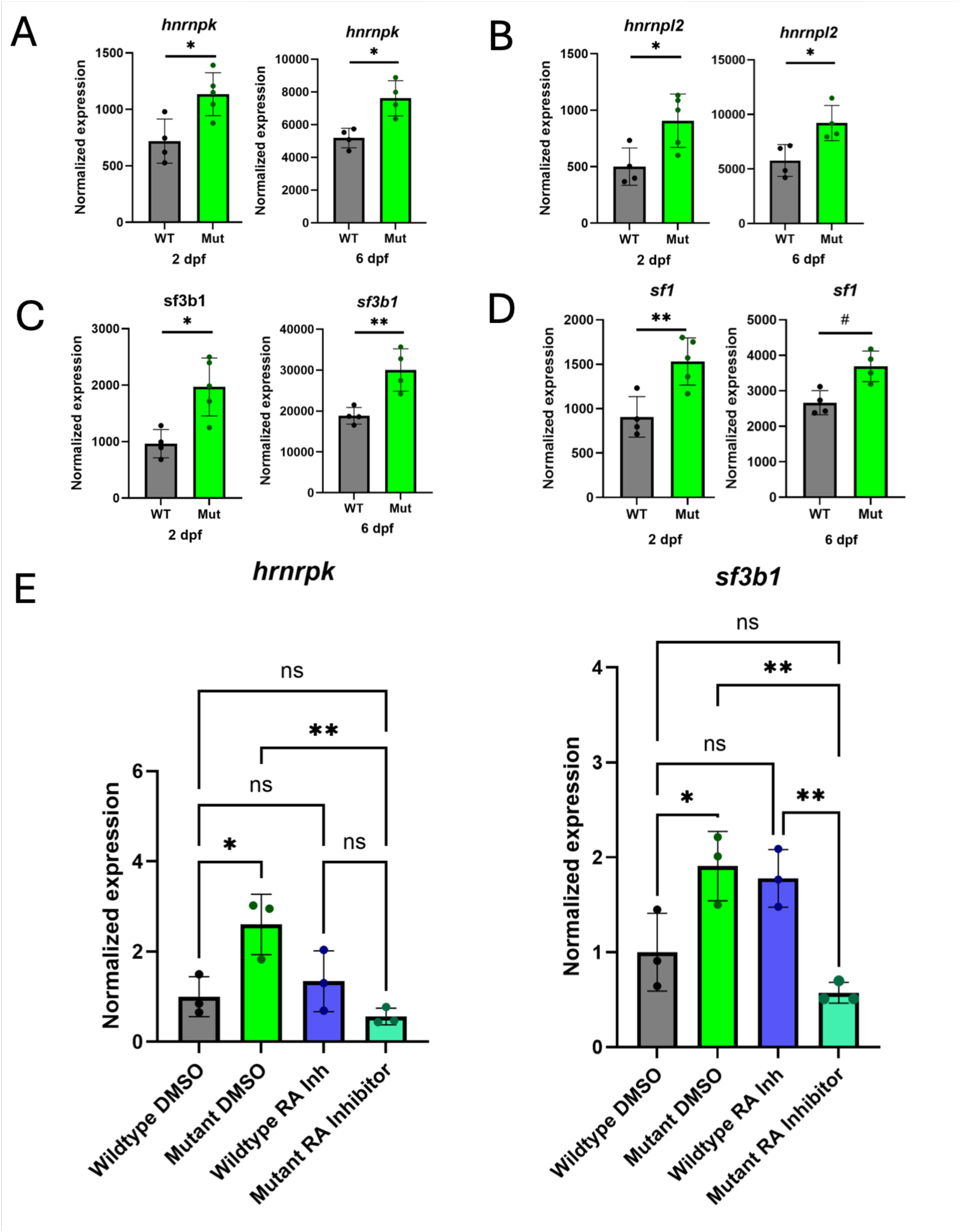
**Increased splicing machinery in *kmt2e* mutants is ameliorated by RA inhibition**. A-D) Expression of RNA processing and splicing genes (*hnrnpk, hnrnpl2, sf3b1,* and *sf1)* in 2 dpf and 6 dpf *kmt2e* mutant and sibling wildtype samples derived from RNA sequencing data. E) RT-qPCR of *hnrnpk* or *sf3b1* performed on *kmt2e* mutant or wildtype siblings treated with either DMSO or the RA inhibitor/BMS493 (n=3/group) at 6 dpf. One-Way ANOVA with Tukey HSD post hoc tests: Ns=not significant; * p<0.05; ** p<0.01; *** p<0.001, **** p<0.0001, # p<0.1. RNA-seq-derived plots denote adjusted p-values.

## Discussion

Our findings identify *kmt2e* as an important regulator of neuronal development and brain structure in zebrafish. Loss of *kmt2e* increased the number of proliferating neurons in the developing 2 dpf brain and, using hindbrain noradrenergic neurons as a test population, we found that this increase translated into an excess of differentiated neurons. Our data implicate RA signaling as a likely mediator of this phenotype: Mutants had enhanced RA signaling and enzymes involved in RA signaling, and inhibition of RA signaling mitigated several of the cellular and molecular phenotypes. Overall, our results point to a working model where enhanced RA signaling in *kmt2e* mutants may expand the pool of progenitor cells, which increases the number of differentiating neurons and expression of transcriptional machinery required for this process. Modulation of RA signaling may be a druggable target that warrants further investigation in autism and related conditions.

Our findings indicate that an early increase in RA signaling in *kmt2e* mutants may result in elevated proliferation and differentiation of cells committed to develop into neurons. It remains unclear whether this increase is due to extension of the the developmental window of this proliferation or more neurons being made during the typical window. Inhibition of RA signaling at 2 dpf appeared to partially restore this change (Figure 5). The number of noradrenergic neurons in the RA inhibitor-treated mutant fish was still higher than in wildtypes, which, combined with the observed increase in proliferating cells and TH+ cells at 2 dpf, points to dysregulation of RA signaling possibly even earlier in development. Increased proliferation is consistent with previous work in *kmt2e^+/-^* mice that found haploinsufficiency increased the number and size of cells in the amygdala [15]. However, additional mechanisms could also contribute to the increased brain size, like the previously reported reduction in synaptic pruning [16].

While our model implicates RA dysregulation by *kmt2e* as an upstream signaling pathway that leads to macrocephalic phenotypes, how *kmt2e* enhances RA signaling remains unclear. A previous study showed that epigenetic reprogramming in response to RA signaling required *KMT2E* [14]. One hypothesis is that *kmt2e* acts in a feedback loop to downregulate expression of genes involved in RA synthesis. This can manifest in several different ways, such as *kmt2e* localizing to different areas of chromatin or through *kmt2e* recruiting different partners in response to RA signaling. If RA signaling influences *kmt2e* localization or partner specificity, which then turns off RA metabolism genes, that would position enhanced RA signaling as the initial signal that cascades into the downstream effects on proliferation and splicing.

Defining the immediate and downstream processes affected by *KMT2E* orthologs is critical for leveraging model organism research for improved treatment options. Our results demonstrate the utility of zebrafish for identifying candidate molecular pathways that can be prioritized in pharmacological studies. By imaging the translucent brains at the earliest stages of brain development and testing candidate mechanisms identified by transcriptomics, we identified a key regulator of brain size in *kmt2e* mutants. In future work, the high-throughput capacity of zebrafish and the clear phenotype we have characterized could enable screening of many compounds that can modulate this phenotype or RA signaling.

## Materials and Methods

### Zebrafish Husbandry and Line Generation

Zebrafish experiments were performed as approved by the UMass Chan Institutional Animal Care and Use Committee (IACUC protocols IPROTO202300000053) and UAB Institutional Animal Care and Use Committee (IACUC protocols 22155 and 21744). Animals were maintained on a 14 h/10 h light/dark cycle at 28°C. The protocol for generating the mutants used in this study was previously described [17] and was generated in the EK background. Larval zebrafish were grown in 100-mm Petri dishes at a density of 50 fish/dish or 150-mm Petri dishes at a density of 150 fish/dish for all experiments except those involving pharmacological agents. In pharmacology experiments, fish were raised to 2 dpf at the previous density in 100-mm Petri dishes, and then placed in 12-well plates at a density of 15 fish/well. Debris was removed before experiments, and only healthy fish with swim bladders were included in this study. All fish used for these experiments were generated by a heterozygous incross, meaning the experimenter was blind until after genotyping, and clutch-to-clutch variability was controlled for [36,37].

### Immunohistochemistry and Imaging

#### General staining procedures

Phosphorylated-Erk (pErk) and total-Erk (tErk) staining was performed as previously described [17,28,38]. Briefly, larvae were raised in 150-mm Petri dishes at a density of less than 150 fish per dish, or in 12-well plates with fabricated sieves at a density of less than 15 fish/well with DMSO or a pharmacological agent dissolved in DMSO. 30 minutes before fixation in 4% PFA in PBS, larvae were given 30 minutes without handling or stimulation. Larvae were then fixed within 10 seconds of handling, stored at 4 ⁰C, and washed 3 times with PBST 16 hours later. Fish stained for anything but pErk were prepared identically, except there was no 30-minute period without handling or stimulation.

The antibody staining protocol started with an antigen retrieval step, where fish were incubated at room temperature for 10 minutes, then at 70 ⁰C for 20 minutes in 150 mM Tris. Samples were then washed twice in PBST for 5 minutes and then incubated in a bleach solution (1% KOH, 3% H2O2) for 10-15 minutes until pigmentation was gone. After three five-minute washes in PBST, larvae were placed in 2 mL of 0.05% Trypsin-EDTA on ice for 45 minutes. After two rapid washes and one 10-minute wash in PBST, fish were placed in blocking solution (2% Normal Goat Serum, 1% BSA, 1% DMSO in PBST) for one hour, and then placed in primary antibody solution (1%BSA, 1%DMSO in PBST, plus primary antibodies) for two days on a shaker at 4 ⁰C. Primary antibodies used in this study are: total-Erk (anti-Mouse; 1.5:500; Cell Signaling catalog: 4696S), phospho-Erk (anti-Rabbit; 1:500; Cell Signaling catalog: 4370S), TH (anti-Rabbit; 1:500; Millipore catalog: AB152), PCNA (ant-Mouse, 1:500; Millipore catalog: MAB424-25UG), GFP (Anti-Chicken; 1:500; Millipore catalog: AB16901).

After three more five-minute washes in PBST, the larvae were incubated in secondary antibody solution (1% BSA, 1% DMSO in PBST, plus secondary antibodies) for two days. Secondary antibodies used in this study are: Mouse 647 (Goat anti-Mouse 647; 1:500; Invitrogen catalog number: A21240), Mouse 488 (Goat anti-Mouse 488; 1:500; Invitrogen catalog number: A11001), Rabbit 488 (Goat anti-Rabbit 488; 1:500; Invitrogen catalog number: A11088), and Chicken 488 (Goat anti-chicken 488; 1:500; Invitrogen catalog number: A11039). Samples were considered light sensitive after this point. If Topro-far red (Invitrogen catalog number: T3605) was added, samples were washed three times in PBST and incubated for 30 minutes at RT in PBST at a concentration of 1:4000. Larvae were washed 3 times with PBST and then mounted using 2% low-melting agarose (Fisher Bioreagents Catalog: BP165-25). After solidifying, blocks of larvae were placed on a 100-mm Petri dish, and more agarose was applied. After cooling, PBS was added to the dish before imaging. Images were taken using a Zeiss LSM upright confocal microscope with a 20x/1.0 NA water-dripping objective. Larvae were removed from the agar and genotyped after the experiment. Data for cell counts and RA quantification is included in Supplementary Table 10.

### Image Analysis

#### Brain activity maps

For phospho-Erk (pErk) and total-Erk (tErk) analysis, we used our established brain structure and activity map pipeline [17,28,38]. Briefly, the tErk channel of the confocal stacks was used to register the image to a standard reference brain using the Computational Morphometry Toolkit (CMTK) [39,40]. Differences in the ratio of pErk to tErk between conditions were used to generate the activity maps, and differences in the morphing of the tErk channel during the registration process were used to generate the structure maps. For 2 dpf animals, a reference wildtype brain was used to register, and maps that used 2 dpf images have the reference image superimposed for structural reference.

#### TH-stains

Z-stacks of wildtype and mutant fish containing the area postrema (AP) and medulla oblongata (MO) were isolated from the rest of the images and placed into a folder with a file name containing only the experiment image number identifier. Because the fish were produced from a heterozygous in-cross, stained together, and genotyped after imaging, the identifier did not correlate with genotype, so the scorer was blind to genotyping during analysis. The scorer then used FIJI’s multi-point counter tool to manually count TH+ cells. To complement this analysis, we also generated maps of differential TH expression, treating the TH signal as the pErk signal in the brain activity map pipeline. Unlike the pErk pipeline, TH was not normalized to total-Erk.

#### PCNA stains

PCNA images were anonymized as described with TH images. Z-stacks of wildtype and mutant fish containing the bilateral hindbrain proliferation zones of the 2 dpf larvae were isolated and placed in a single folder. Then the scorer adjusted the threshold consistently across all images to remove background noise and only include PCNA+ cells. Cells were then manually counted with FIJI’s multi-point counter tool.

#### GFP stains in RA-reporter line

RA signaling was quantified by performing IHC on *kmt2e* fish crossed with *kmt2e* fish also heterozygous for an RA-reported line (*12xRARE:EGFP*) [31]. GFP+ fish were sorted and used for the staining. RA images were anonymized like the above images, and the brainstem area with GFP signal was isolated in a Z-projection. FIJI’s measure tool was then used to quantify integrated density, area, and intensity of the ROIs.

#### Bulk RNA Sequencing and Analysis

RNA sequencing was performed as previously described by our group [38,41]. Zebrafish from a heterozygous incross were raised in standard husbandry conditions described above. At 2, 3, or 6 dpf, heads were collected from anesthetized zebrafish (Syncaine MS 222 Fish Anesthetic) and stored at -80°C until RNA extraction. The rest of the body was collected and genotyped. 3-5 larval heads were combined to make a single sample, and 4 mutant and 4 wildtype samples were prepared. RNA extractions were carried out using the E.Z.N.A. MicroElute Total RNA Kit (Omega Bio-Tek R6834-02), and the concentration and purity of RNA were determined through nanodropping on a ThermoScientific Nanodrop One Spectrophotometer.

Reverse transcription (RT) was performed as follows: 6 uL of RNA sample was combined with mix#1 (0.3 μL of 10 μM RT Oligo (5′-AGACGTGTGCTCTTCCGATCT(30)VN-3′), 3 μL of 10 mM dNTP mix (Thermo-Fischer, R0192), 0.3 μL of an RNase Inhibitor 40 U/μL (Life Technologies, AM2694), and 2.5 μL of 1 M Trehalose (Life Sciences, TS1M-100)). After incubation at 72°C for 3 minutes, samples were placed on ice while the next mix was finished. 18 μL of mix#2 (6 μL of 5X Maxima RT Buffer (Thermo-Fischer, EP0751), 0.3 μL of Maxima RNase H-Minus RT 200 U/μL (Thermo-Fischer, EP0751), 10.35 μL of 1 M Trehalose (Life Sciences TS1M-100), 0.3 μL of 1 M MgCl2 (Invitrogen, AM9530G), 0.3 μL of 10 μM TSO (5′-AGACGTGTGCTCTTCCGATCTNNNNNrGrGrG-3′), and 0.75 μL of RNase Inhibitor 40 U/μL (Life Technologies, AM2694)) was added, mixed with a pipeptte thoroughly by pipetting up and down 20-30 times, and incubated for 90 minutes at 50°C and 5 minutes at 85°C to heat inactivate. 7 μL of this reaction was added to mix#3 (5 μL of nuclease-free water, 0.5 μL of 10 μM PCR Oligo (5′-AGACGTGTGCTCTTCCGATCT-3′), and 12.5 μL of Kapa HiFi HotStart PCR ReadyMix (KAPA Biosystems, KK2601)). The whole transcriptome amplification PCR was then performed using one cycle of 98°C for 3 minutes, 14 cycles of 98 °C for 15 seconds, 67°C for 20 seconds, and 72°C for 6 minutes, and a final extension of 72°C for 5 min. The product was purified using 0.8X AMPure XP SPRI beads (Beckman-Coulter, A63881). cDNA was finally eluted in 10 μL elution buffer, and the sample concentration was determined with the Promega QuantiFluor ONE dsDNA System (Promega, E4870) and Quantus Fluorometer (Promega, E6150).

Samples were diluted to a concentration of 0.2 ng/μL, and Nextera XT DNA library preparation (Illumina, FC-131-1096) was carried out following the manufacturer’s instructions for a final volume of 25 μL. The DNA libraries were normalized by the Heflin Genomics Core using qPCR and sequenced with a NovaSeq 6000. Sequencing reads were aligned to GRCz11 release 104 using the Lawson Lab Zebrafish Transcriptome Annotation version 4.3.2 [42] using the STAR aligner (2.7.3a-GCC- 6.4.0-2.28). The resulting raw count files were normalized using rlog counts method in DESeq2. An example DESeq1 RScript for the Thyme lab’s pipeline with input files are provided at https://github.com/thymelab/BulkRNASeq.

#### Real-time quantitative PCR (RT-qPCR)

Starting at 2 dpf, larval zebrafish were raised in 12-well plates in sieves at a density of less than 15 fish/well. At 6 dpf, larvae were anesthetized as described above, and headcuts were collected. The bodies were genotyped, three heads were pooled per sample, and RNA samples were prepared as described above.

cDNA synthesis was performed using iScript Reverse Transcription Supermix for RT-qPCR (Bio-Rad #1708840). 200 ng of RNA template was used. RT-qPCR was performed with SsoAdvanced Universal SYBR Green Supermix (Bio-Rad #1725271) with 4 ng of input using a Bio-Rad CFX96 Touch Real-Time PCR Detection System Module on a C1000 Touch Thermal Cycler.

Because *kmt2e* affected several of the standard housekeeping genes in the bulk sequencing data, the *rpl13a* gene we normally use [38] could not be used as a housekeeping gene. We calculated the log2fold change, adjusted p-value, mean gene expression, standard deviation of gene expression, and coefficient of variance (cv) to generate a list of candidate reference genes (Table S11). Several were tried, including *polr2a* [43] and *os9* [44], which were previously used as reference genes in other contexts, but they were affected by genotype, RA inhibition, or both (Table S12). We then tested if eye-related genes had stable expression across samples, and we found that *otx5* and *pitx3* had substantially more stable expression across samples. *otx5* was then used as the reference gene for the RT-qPCR. Gene expression was calculated using the comparative method delta-CT.

#### Data and materials availability

All data are available in the main text, the Supplementary Materials, or appropriate databases. The *kmt2e^uab455^* mutant is available from ZIRC. Code is available from https://github.com/thymelab and Zenodo. Processed imaging data and analysis code for sequencing data are available from Zenodo under DOI: 10.5281/zenodo.21981910. Reviewer access link: https://zenodo.org/records/21981910?preview=1&token=eyJhbGciOiJIUzUxMiJ9.eyJpZCI6IjlhYWI5NjU3LTgzMGEtNDI2Mi1hYWQ4LTQxMjhjMjQyY2E3NyIsImRhdGEiOnt9LCJyYW5kb20iOiJlNDZlMDQ0NzQ1NDVhMWJhMGI0YzQyZDg2Yzc3Mjg4NyJ9.yfbmN0pymHHRfWcHPmkCav5ezTE3KevyZoh0OSob9TOf0B7k_LY9y60E2a3bHH6D9FiYuuG_S5VVjLfDhXQ9qw. RNA-sequencing data, raw counts, and fastq files are available from GEO under the access number GSE342159.

## Acknowledgments

We thank the Heflin Genomics Institute at UAB, the UAB and UMass Chan fish facility staff, and the Research Computing teams at UAB and UMass Chan for supporting this study. We also thank members of the Thyme lab for technical support, and particularly Mary ES Capps for assistance with RNA sequencing experiments. We also thank Dr. Joshua Waxman, who gifted the 12XRARE:EGFP retinoic acid sensor line. This research was funded by the following sources: NIH Grant R00 MH110603 (SBT), NIH Grant K99 MH110603 (SBT), NIH Grant DP2NS132107 (S.B.T.), Klingenstein-Simons Fellowship Award in Neuroscience (S.B.T.), National Alliance for Research on Schizophrenia & Depression (NARSAD) New Investigator Award from the Brain and Behavior Research Foundation (S.B.T.), Simons Foundation Simons Foundation Autism Research Initiative (SFARI) Pilot Award 976210 (S.B.T.), McNulty Award from Civitan International Resource Center (S.B.T.)

## Author contributions

BLB, VM, and SBT conceptualized the study. BLB, VM, and SBT performed experiments. BLB and SBT performed data analysis. BLB and SBT wrote the original manuscript. All authors revised and approved the final version of the manuscript.

## References

1. Salkić A, Tideman M, Martini MI, Larsson H, Lichtenstein P, Chang Z, et al. The proportion of intellectual disability in autism spectrum disorder over two decades. Psychiatry Res. 2026;363: 117246. doi:10.1016/j.psychres.2026.117246

2. Maenner MJ, Warren Z, Williams AR, Amoakohene E, Bakian AV, Bilder DA, et al. Prevalence and characteristics of Autism Spectrum Disorder among children aged 8 years — Autism and developmental disabilities monitoring network, 11 sites, united states, 2020. MMWR Surveill Summ. 2023;72: 1–14. doi:10.15585/mmwr.ss7202a1

3. Hodges H, Fealko C, Soares N. Autism spectrum disorder: definition, epidemiology, causes, and clinical evaluation. Transl Pediatr. 2020;9: S55–S65. doi:10.21037/tp.2019.09.09

4. Abrahams BS, Arking DE, Campbell DB, Mefford HC, Morrow EM, Weiss LA, et al. SFARI Gene 2.0: a community-driven knowledgebase for the autism spectrum disorders (ASDs). Mol Autism. 2013;4: 36. doi:10.1186/2040-2392-4-36

5. Gaugler T, Klei L, Sanders SJ, Bodea CA, Goldberg AP, Lee AB, et al. Most genetic risk for autism resides with common variation. Nat Genet. 2014;46: 881–885. doi:10.1038/ng.3039

6. Velmans C, O’Donnell-Luria AH, Argilli E, Tran Mau-Them F, Vitobello A, Chan MC, et al. O’Donnell-Luria-Rodan syndrome: description of a second multinational cohort and refinement of the phenotypic spectrum. J Med Genet. 2022;59: 697–705. doi:10.1136/jmedgenet-2020-107470

7. O’Donnell-Luria AH, Pais LS, Faundes V, Wood JC, Sveden A, Luria V, et al. Heterozygous variants in KMT2E cause a spectrum of neurodevelopmental disorders and epilepsy. Am J Hum Genet. 2019;104: 1210–1222. doi:10.1016/j.ajhg.2019.03.021

8. Li Y, Fan L, Luo R, Yang Z, Yuan M, Zhang J, et al. Case Report: De novo Variants of KMT2E Cause O’Donnell-Luria-Rodan Syndrome: Additional Cases and Literature Review. Front Pediatr. 2021;9: 641841. doi:10.3389/fped.2021.641841

9. Vecchio D, Panfili FM, Macchiaiolo M, Dentici ML, Trivisano M, Medina CB, et al. Molecular and clinical Insights into KMT2E-Related O’Donnell-Luria-Rodan syndrome in a novel patient cohort. Eur J Med Genet. 2025;73: 104990. doi:10.1016/j.ejmg.2024.104990

10. Mas-Y-Mas S, Barbon M, Teyssier C, Déméné H, Carvalho JE, Bird LE, et al. The Human Mixed Lineage Leukemia 5 (MLL5), a Sequentially and Structurally Divergent SET Domain-Containing Protein with No Intrinsic Catalytic Activity. PLoS ONE. 2016;11: e0165139. doi:10.1371/journal.pone.0165139

11. Ali M, Rincón-Arano H, Zhao W, Rothbart SB, Tong Q, Parkhurst SM, et al. Molecular basis for chromatin binding and regulation of MLL5. Proc Natl Acad Sci USA. 2013;110: 11296–11301. doi:10.1073/pnas.1310156110

12. Zhang X, Novera W, Zhang Y, Deng L-W. MLL5 (KMT2E): structure, function, and clinical relevance. Cell Mol Life Sci. 2017;74: 2333–2344. doi:10.1007/s00018-017-2470-8

13. Zhou P, Wang Z, Yuan X, Zhou C, Liu L, Wan X, et al. Mixed lineage leukemia 5 (MLL5) protein regulates cell cycle progression and E2F1-responsive gene expression via association with host cell factor-1 (HCF-1). J Biol Chem. 2013;288: 17532–17543. doi:10.1074/jbc.M112.439729

14. Pereira-Martins DA, Weinhäuser I, Coelho-Silva JL, França-Neto PL, Almeida LY, Bianco TM, et al. MLL5 improves ATRA driven differentiation and promotes xenotransplant engraftment in acute promyelocytic leukemia model. Cell Death Dis. 2021;12: 371. doi:10.1038/s41419-021-03604-z

15. Li Y-J, Li C-Y, Li C-Y, Hu D-X, Xv Z-B, Zhang S-H, et al. KMT2E Haploinsufficiency Manifests Autism-Like Behaviors and Amygdala Neuronal Development Dysfunction in Mice. Mol Neurobiol. 2023;60: 1609–1625. doi:10.1007/s12035-022-03167-w

16. Gao S, Lin Q, Liu X, Jia M, Zhang A-Y, Feng Z, et al. Mll5 haploinsufficiency attenuates microglial phagocytosis through dysregulated TREM2-SGK3-GSK3β signaling and recapitulates ASD-like behaviors in mice. Nat Commun. 2026;17. doi:10.1038/s41467-026-71922-x

17. Thyme SB, Pieper LM, Li EH, Pandey S, Wang Y, Morris NS, et al. Phenotypic Landscape of Schizophrenia-Associated Genes Defines Candidates and Their Shared Functions. Cell. 2019;177: 478–491.e20. doi:10.1016/j.cell.2019.01.048

18. Maden M. Retinoic acid in the development, regeneration and maintenance of the nervous system. Nat Rev Neurosci. 2007;8: 755–765. doi:10.1038/nrn2212

19. Siegenthaler JA, Ashique AM, Zarbalis K, Patterson KP, Hecht JH, Kane MA, et al. Retinoic acid from the meninges regulates cortical neuron generation. Cell. 2009;139: 597–609. doi:10.1016/j.cell.2009.10.004

20. Mishra S, Kelly KK, Rumian NL, Siegenthaler JA. Retinoic acid is required for neural stem and progenitor cell proliferation in the adult hippocampus. Stem Cell Reports. 2018;10: 1705–1720. doi:10.1016/j.stemcr.2018.04.024

21. Haushalter C, Asselin L, Fraulob V, Dollé P, Rhinn M. Retinoic acid controls early neurogenesis in the developing mouse cerebral cortex. Dev Biol. 2017;430: 129–141. doi:10.1016/j.ydbio.2017.08.006

22. Pei D, Luther W, Wang W, Paw BH, Stewart RA, George RE. Distinct neuroblastoma- associated alterations of PHOX2B impair sympathetic neuronal differentiation in zebrafish models. PLoS Genet. 2013;9: e1003533. doi:10.1371/journal.pgen.1003533

23. Strecker R, Weigt S, Braunbeck T. Cartilage and bone malformations in the head of zebrafish (Danio rerio) embryos following exposure to disulfiram and acetic acid hydrazide. Toxicol Appl Pharmacol. 2013;268: 221–231. doi:10.1016/j.taap.2013.01.023

24. Currey L, Harvey T, Pelenyi A, Piper M, Thor S. Mechanisms of brain overgrowth in autism spectrum disorder with macrocephaly. Front Neurosci. 2025;19: 1586550. doi:10.3389/fnins.2025.1586550

25. McCaffery P, Deutsch CK. Macrocephaly and the control of brain growth in autistic disorders. Prog Neurobiol. 2005;77: 38–56. doi:10.1016/j.pneurobio.2005.10.005

26. Ma Z, Zhu P, Shi H, Guo L, Zhang Q, Chen Y, et al. PTC-bearing mRNA elicits a genetic compensation response via Upf3a and COMPASS components. Nature. 2019;568: 259–263. doi:10.1038/s41586-019-1057-y

27. El-Brolosy MA, Kontarakis Z, Rossi A, Kuenne C, Günther S, Fukuda N, et al. Genetic compensation triggered by mutant mRNA degradation. Nature. 2019;568: 193–197. doi:10.1038/s41586-019-1064-z

28. Randlett O, Wee CL, Naumann EA, Nnaemeka O, Schoppik D, Fitzgerald JE, et al. Whole-brain activity mapping onto a zebrafish brain atlas. Nat Methods. 2015;12: 1039– 1046. doi:10.1038/nmeth.3581

29. Zawerton A, Mignot C, Sigafoos A, Blackburn PR, Haseeb A, McWalter K, et al. Widening of the genetic and clinical spectrum of Lamb-Shaffer syndrome, a neurodevelopmental disorder due to SOX5 haploinsufficiency. Genet Med. 2020;22: 524–537. doi:10.1038/s41436-019-0657-0

30. Holzschuh J, Barrallo-Gimeno A, Ettl A-K, Durr K, Knapik EW, Driever W. Noradrenergic neurons in the zebrafish hindbrain are induced by retinoic acid and require tfap2a for expression of the neurotransmitter phenotype. Development. 2003;130: 5741– 5754. doi:10.1242/dev.00816

31. Waxman JS, Yelon D. Zebrafish retinoic acid receptors function as context-dependent transcriptional activators. Dev Biol. 2011;352: 128–140. doi:10.1016/j.ydbio.2011.01.022

32. Pollock LM, Xie J, Bell BA, Anand-Apte B. Retinoic acid signaling is essential for maintenance of the blood-retinal barrier. FASEB J. 2018;32: 5674–5684. doi:10.1096/fj.201701469R

33. Laserna EJ, Valero ML, Sanz L, del Pino MMS, Calvete JJ, Barettino D. Proteomic analysis of phosphorylated nuclear proteins underscores novel roles for rapid actions of retinoic acid in the regulation of mRNA splicing and translation. Mol Endocrinol. 2009;23: 1799–1814. doi:10.1210/me.2009-0165

34. Choufani S, McNiven V, Cytrynbaum C, Jangjoo M, Adam MP, Bjornsson HT, et al. An HNRNPK-specific DNA methylation signature makes sense of missense variants and expands the phenotypic spectrum of Au-Kline syndrome. Am J Hum Genet. 2022;109: 1867–1884. doi:10.1016/j.ajhg.2022.08.014

35. Au PYB, Goedhart C, Ferguson M, Breckpot J, Devriendt K, Wierenga K, et al. Phenotypic spectrum of Au-Kline syndrome: a report of six new cases and review of the literature. Eur J Hum Genet. 2018;26: 1272–1281. doi:10.1038/s41431-018-0187-2

36. Joo W, Vivian MD, Graham BJ, Soucy ER, Thyme SB. A Customizable Low-Cost System for Massively Parallel Zebrafish Behavioral Phenotyping. Front Behav Neurosci. 2020;14: 606900. doi:10.3389/fnbeh.2020.606900

37. Cummings CE, Bastien BL, Martinez JA, Luo J, Thyme SB. StrIPETrack: a real-time, ROI-flexible tracking platform for high-throughput zebrafish behavior. Biol Open. 2026;15. doi:10.1242/bio.062503

38. Capps MES, Moyer AJ, Conklin CL, Martina V, Torija-Olson EG, Klein MC, et al. Disrupted diencephalon development and neuropeptidergic pathways in zebrafish with autism-risk mutations. Proc Natl Acad Sci USA. 2025;122: e2402557122. doi:10.1073/pnas.2402557122

39. Jefferis GSXE, Potter CJ, Chan AM, Marin EC, Rohlfing T, Maurer CR, et al. Comprehensive maps of Drosophila higher olfactory centers: spatially segregated fruit and pheromone representation. Cell. 2007;128: 1187–1203. doi:10.1016/j.cell.2007.01.040

40. Rohlfing T, Maurer CR. Nonrigid image registration in shared-memory multiprocessor environments with application to brains, breasts, and bees. IEEE Trans Inf Technol Biomed. 2003;7: 16–25. doi:10.1109/titb.2003.808506

41 Bastien BL, Li EH, Capps MES, Thyme SB. Znf804a is a regulator of circadian behaviors in zebrafish. BioRxiv. 2026. doi:10.64898/2026.04.29.721668

42. Lawson ND, Li R, Shin M, Grosse A, Yukselen O, Stone OA, et al. An improved zebrafish transcriptome annotation for sensitive and comprehensive detection of cell type- specific genes. eLife. 2020;9. doi:10.7554/eLife.55792

43. Risso D, Ngai J, Speed TP, Dudoit S. Normalization of RNA-seq data using factor analysis of control genes or samples. Nat Biotechnol. 2014;32: 896–902. doi:10.1038/nbt.2931

44. Hwang KW, Yun JW, Shin YJ, Lee HJ, Kim HS. Refining housekeeping genes and demonstrating their potential for clinical and experimental applications. Comput Biol Med. 2025;194: 110546. doi:10.1016/j.compbiomed.2025.110546

