## Supplementary Figures and Tables for "Enhanced RA signaling promotes macrocephaly in *kmt2e* zebrafish mutants": Supplementary File.docx

Supplementary Information

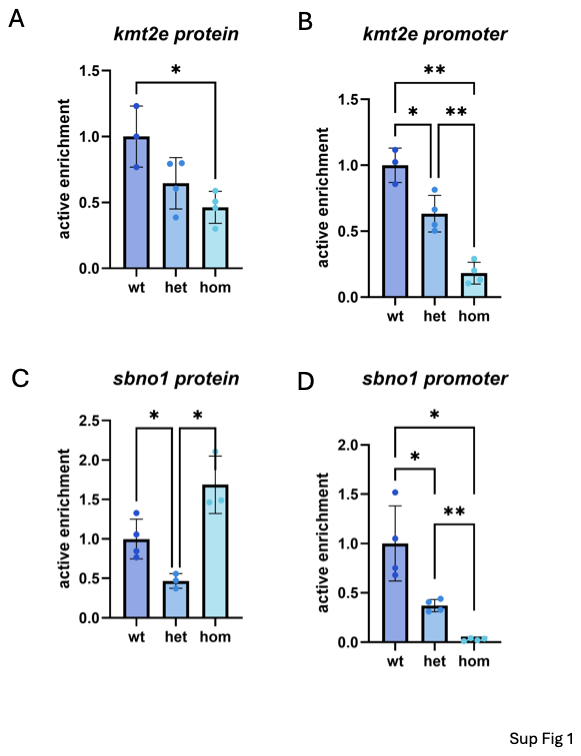

Figure S1: **Promoter-targeted mutations substantially reduces mRNA**. qPCR quantifying expression of mutated gene in mutant, heterozygous, and wildtype siblings for A) *kmt2e* protein mutants, B) *kmt2e* promoter mutants, C) *sbno1* protein mutants, D) *sbno1* promoter mutants; * p<0.05; ** p<0.01; *** p<0.001, **** p<0.0001.

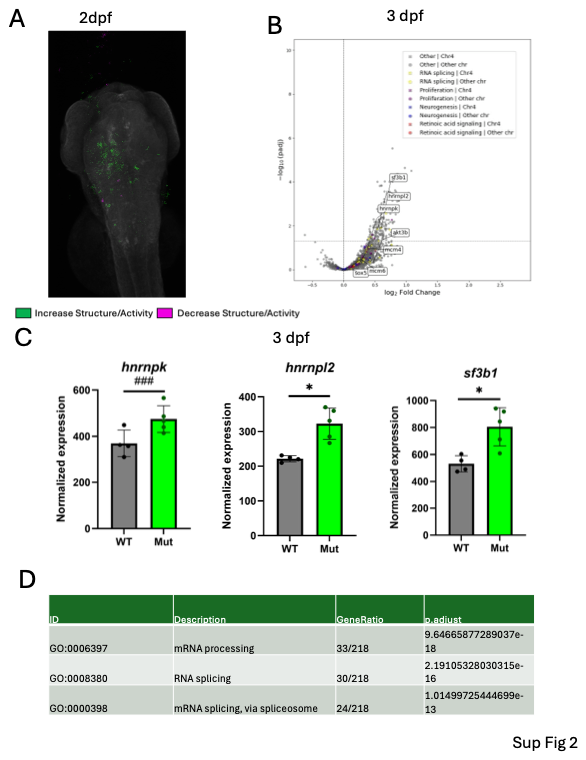

Figure S2: **Early brain and molecular changes in *kmt2e* mutants:** A) Brain structure map of *kmt2e* mutants compared to wildtype at 2 dpf. B) Volcano plots representing changes in gene expression in *kmt2e* promoter mutants compared to wildtype controls at 3 dpf in the protein-targeting allele. Notably, this dataset had fewer reads than the 2dpf and 6dpf datasets, and did not detect as many genes. C) Expression of RNA processing and splicing genes (*hnrnpk, hnrnpl2, sf3b1)* in 3 dpf *kmt2e* mutant and sibling wildtype samples derived from RNA sequencing data. D) Select top terms from Gene Ontology (GO) analysis from RNA sequencing analysis for 3 dpf fish. * p<0.05; ** p<0.01; *** p<0.001, **** p<0.0001, # p<0.1, ## p<0.15, ### p<0.2. RNA-seq-derived plots denote adjusted p-values. Wildtype n=4 and mutant n=5.

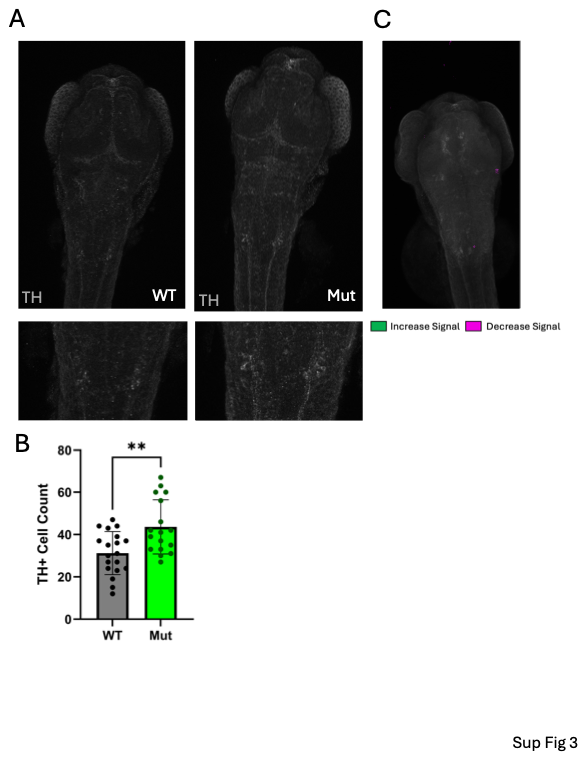

Figure S3: **Increases in TH+ cells starts early in development.** A) Representative images of tyrosine hydroxylase in *kmt2e* mutant and sibling wildtype control 2 dpf fish. B) Quantification of TH+ cell count in mutant and wildtype siblings (Wildtype n=19, Mutant n=17). C) Map representing differences in TH signal in mutants compared to wildtype siblings in images registered to a reference image. These are representations of areas showing statistically significant differences in structure or activity, with green indicating increases and pink decreases. Notably, the TH neurons were more diffuse at this stage and not in stereotyped positions, likely masking the increase in neurons detected in S3B. * p<0.05; ** p<0.01; *** p<0.001, **** p<0.0001.

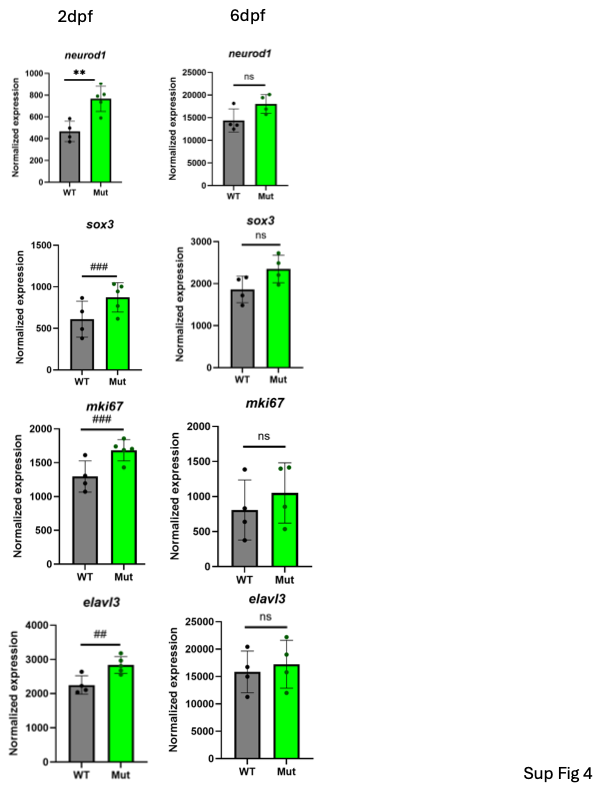

Figure S4: **Panel of neural development genes at 2 dpf and 6 dpf fish.** Bar plot representing normalized expression of several genes related to neurodevelopment in 2 dpf and 6 dpf *kmt2e* mutant and sibling wildtype control samples. All unadjusted p-values comparisons at 2 dpf are p<0.05, and statistical significance denoted is adjusted p-values: * p<0.05; ** p<0.01; *** p<0.001, **** p<0.0001, # p<0.1, ## p<0.15, ### p<0.2. RNA-seq-derived plots denote adjusted p-values. Wildtype n=4 for 2dpf and 6dpf experiments and mutant n=4 for 6dpf experiments and 5 for 2dpf experiments.

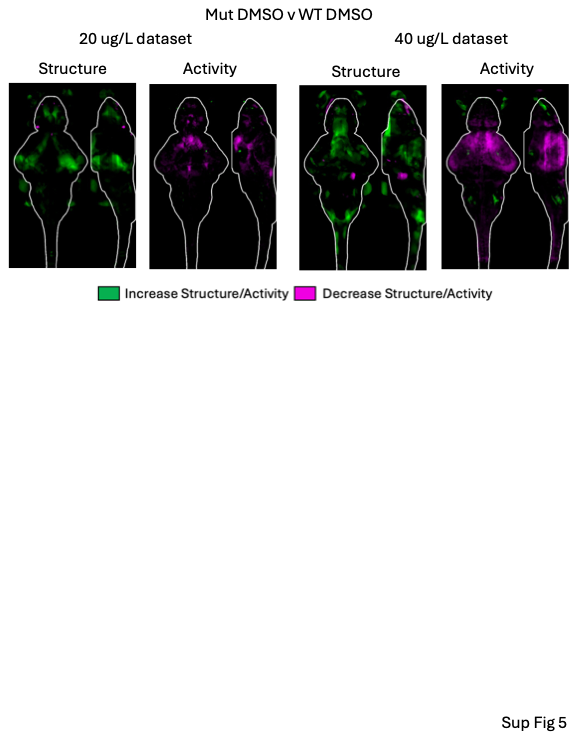

Figure S5: **Brain structure increases in DMSO-treated *kmt2e* mutants compared to wildtype siblings.** A) Brain structure and activity maps of *kmt2e* mutants treated with DMSO compared to wildtype siblings treated with BMS493. These fish were siblings of fish in Figure 5A. These are representations of areas with statistically significant differences in mutants compared to wildtype siblings in structure or activity, with green indicating increases in activity/structure and pink representing decreases in activity/structure. Mutant DMSO n=21 for the 20 ug/L experiment and 22 for the 40 ug/L experiment; heterozygous + wildtype n=42 for the 20 ug/L experiment and 48 for the 40 ug/L experiment.

Table S1: DEG of 2dpf mutants compared to wildtype siblings

Table S2: Normalized gene reads for 2dpf mutants compared to wildtype siblings

Table S3: GO Analysis for 2dpf RNA seq datasets

Table S4: DEG of 6dpf mutants compared to wildtype siblings

Table S5: Normalized gene reads for 6dpf mutants compared to wildtype siblings

Table S6: GO Analysis for 6dpf RNA seq datasets

Table S7: DEG of 3dpf mutants compared to wildtype siblings

Table S8 Normalized gene reads for 3dpf mutants compared to wildtype siblings

Table S9: GO Analysis for 3dpf RNA seq datasets

Table S10: Table of Data Quantification By Figure Panel

Table S11: Reference gene candidate lists

Table S12: qPCR of Reference Genes, Primers, and Guides
